# SNCA downregulation in glioblastoma: Stiffness-dependent regulation and association with proliferative signaling

**DOI:** 10.64898/2026.12.09.772623

**Authors:** Gabrielle Inserra, Gryson Bae, Sarah Balghonaim, Khanh Pham, Vincent M Tutino

## Abstract

Glioblastoma (GBM) is a highly aggressive brain malignancy characterized by uncontrolled cell proliferation. Increased extracellular matrix stiffness promotes proliferative signaling, yet the underlying molecular mechanisms remain incompletely understood. Alpha-synuclein (SNCA), a presynaptic neuronal protein extensively studied in neurodegenerative disorders, has recently emerged as a potential regulator of GBM progression and a direct transcriptional target of the tumor suppressor protein p53. In this study, bulk transcriptomic analysis revealed consistent SNCA downregulation across four independent human GBM datasets, while Ingenuity Pathway Analysis linked SNCA downregulation to predicted activation of proliferation-associated pathways. Single-cell RNA sequencing supported these findings, demonstrating markedly reduced SNCA expression in human GBM cell populations. Imaging mass cytometry further revealed reduced SNCA expression within U87 xenograft tumors compared with surrounding brain tissue. To investigate the relationship between matrix stiffness, SNCA expression, and GBM cell proliferation, U87 human GBM cells were cultured on stiffness-tunable polyacrylamide hydrogels of varying stiffness. Increased substrate stiffness suppressed SNCA expression while promoting cell cycle activity. Functionally, siRNA-mediated SNCA knockdown under low-stiffness conditions increased the expression of cell cycle-associated proteins, suggesting that endogenous SNCA restrains proliferative signaling. Consistent with these findings, SNCA knockdown increased spheroid size and altered morphology in GBM cells in a cell line-dependent manner, with comparatively modest changes in astrocytes. Together, these findings identify SNCA as a stiffness-responsive protein in U87 cells and suggest that its depletion may contribute to proliferative signaling in GBM.

## Introduction

Glioblastoma (GBM) is the most common malignant primary brain tumor in adults and is classified by the World Health Organization (WHO) as an IDH-wildtype, CNS grade 4 diffuse glioma [1, 2]. It is characterized by rapid growth, diffuse infiltration, cellular heterogeneity, and resistance to treatment [2, 3]. The 2026 Central Brain Tumor Registry of the United States (CBTRUS) report recorded an annual average of 11,047 newly diagnosed IDH-wildtype GBMs during 2019-2023; median relative survival was 10 months, and five-year relative survival was 6.5% [1]. Standard treatment for eligible patients includes maximal safe surgical resection followed by radiotherapy with concurrent and adjuvant temozolomide [2]. However, diffuse infiltration limits complete resection, while tumor cell heterogeneity and plasticity contribute to treatment resistance and recurrence [2–4]. Understanding how the tumor microenvironment regulates GBM cell behavior may help identify additional mechanisms contributing to disease progression.

The GBM tumor microenvironment comprises malignant and nonmalignant cells, blood vessels, soluble factors, and the extracellular matrix (ECM), which together provide biochemical and mechanical signals that regulate tumor cell behavior [5–7]. The healthy brain ECM is relatively soft and rich in hyaluronan and proteoglycans, whereas GBM is associated with altered deposition and organization of matrix components, including collagens, fibronectin, and laminins [5, 6]. These changes can alter local tissue mechanics, although GBM stiffness is spatially heterogeneous and depends on the measurement method and model. In an orthotopic mouse model, tumors were stiffer than peritumoral brain tissue, with softer tumor edges than cores [8]. Experimental studies also demonstrate context-dependent responses to matrix stiffness. Increased substrate stiffness enhanced glioma cell proliferation in two-dimensional (2D) culture [9], whereas decreasing matrix stiffness increased proliferation of patient-derived GBM cells in 3D hydrogels [10]. In another 3D model, softer matrices favored glycolytic metabolism and migration while reducing proliferation through responses involving CD44 and integrins [8]. These findings establish matrix mechanics as a regulator of GBM cell behavior but indicate that the direction of the response depends on the cellular and matrix context. The molecular mechanisms linking matrix stiffness to cell cycle regulation in GBM require further investigation.

Alpha-synuclein, a protein encoded by SNCA, is a presynaptic protein in involved in synaptic vesicle function and neurotransmitter release; its abnormal accumulation and aggregation are associated with Parkinson’s disease and other synucleinopathies [11]. Recent studies have identified a potential tumor-suppressive role for SNCA in glioma. Duplan et al. reported reduced SNCA expression in GBM biopsies and showed that p53-dependent alpha-synuclein expression reduced cyclin D1 levels and GBM cell proliferation. SNCA also reduced O⁶-methylguanine-DNA methyltransferase expression and restored temozolomide sensitivity in resistant U87 cells [12]. More recently, Yu et al. found that SNCA suppressed glioma proliferation and invasion, with CDH13-JNK/c-Jun signaling contributing to its effects on migration and invasion [13]. Our recent comparative transcriptomic analysis also identified reduced SNCA expression in GBM and vascular injury datasets [14]. However, differences in bulk brain tissue expression may partly reflect differences in cellular composition, particularly the abundance of neurons, and do not establish tumor-cell-intrinsic suppression. Whether matrix stiffness regulates SNCA expression in GBM cells and how this response relates to cell cycle activity have not been established by these studies.

In this study, we examined SNCA expression across four independent human GBM bulk transcriptomic datasets and single-cell RNA sequencing (scRNA-seq) data and used pathway analysis to investigate predicted associations with proliferative signaling. We further evaluated the spatial distribution of SNCA in tumors and surrounding brain tissue from a U87 xenograft nude rat model using imaging mass cytometry. To investigate stiffness-dependent responses, we cultured U87 cells on fibronectin-infused polyacrylamide hydrogels with tunable stiffness and examined SNCA expression and cell cycle activity. Finally, we used siRNA-mediated SNCA knockdown to assess cell cycle-associated protein expression under low-stiffness conditions and spheroid growth and morphology in GBM cell lines including U87, U251, and A1207 cells, as well as IMA 2.1 mouse astrocytes. Together, these complementary approaches were designed to determine whether SNCA is stiffness-responsive in GBM cells and whether its depletion is associated with increased proliferative signaling.

## Results

### SNCA expression is reduced in glioblastoma tumors and associated with patient survival

To investigate the clinical relevance of SNCA in gliomas, SNCA mRNA expression was compared between GBM, lower-grade glioma (LGG), and non-neoplastic brain tissue. SNCA expression was significantly reduced in both GBM and LGG compared with healthy brain tissue, with the lowest expression seen in the GBM group (**Fig. 1A**). To determine whether SNCA expression was associated with patient outcomes, Kaplan-Meier survival analyses were performed following stratification of patients based on tumor SNCA expression. Among patients who received temozolomide treatment, low SNCA expression was associated with significantly shorter overall survival compared with high SNCA expression (**Fig. 1B**). A similar association was observed among patients who did not receive temozolomide, with patients exhibiting low SNCA expression demonstrating substantially shorter overall survival (**Fig. 1C**). To further explore the relationship between patient outcomes and SNCA expression, overall survival was compared between temozolomide-treated and untreated patients following stratification by tumor SNCA expression. Among patients with high SNCA-expressing tumors, temozolomide treatment was not associated with a statistically significant difference in overall survival (**Fig. 1D**). In contrast, patients with low SNCA-expressing tumors showed significantly longer survival with temozolomide treatment (**Fig. 1E**). Collectively, these findings associate low tumor SNCA expression with shorter overall survival in GBM patients and suggest that temozolomide-associated survival outcomes may differ according to tumor SNCA expression.

**Figure 1.**
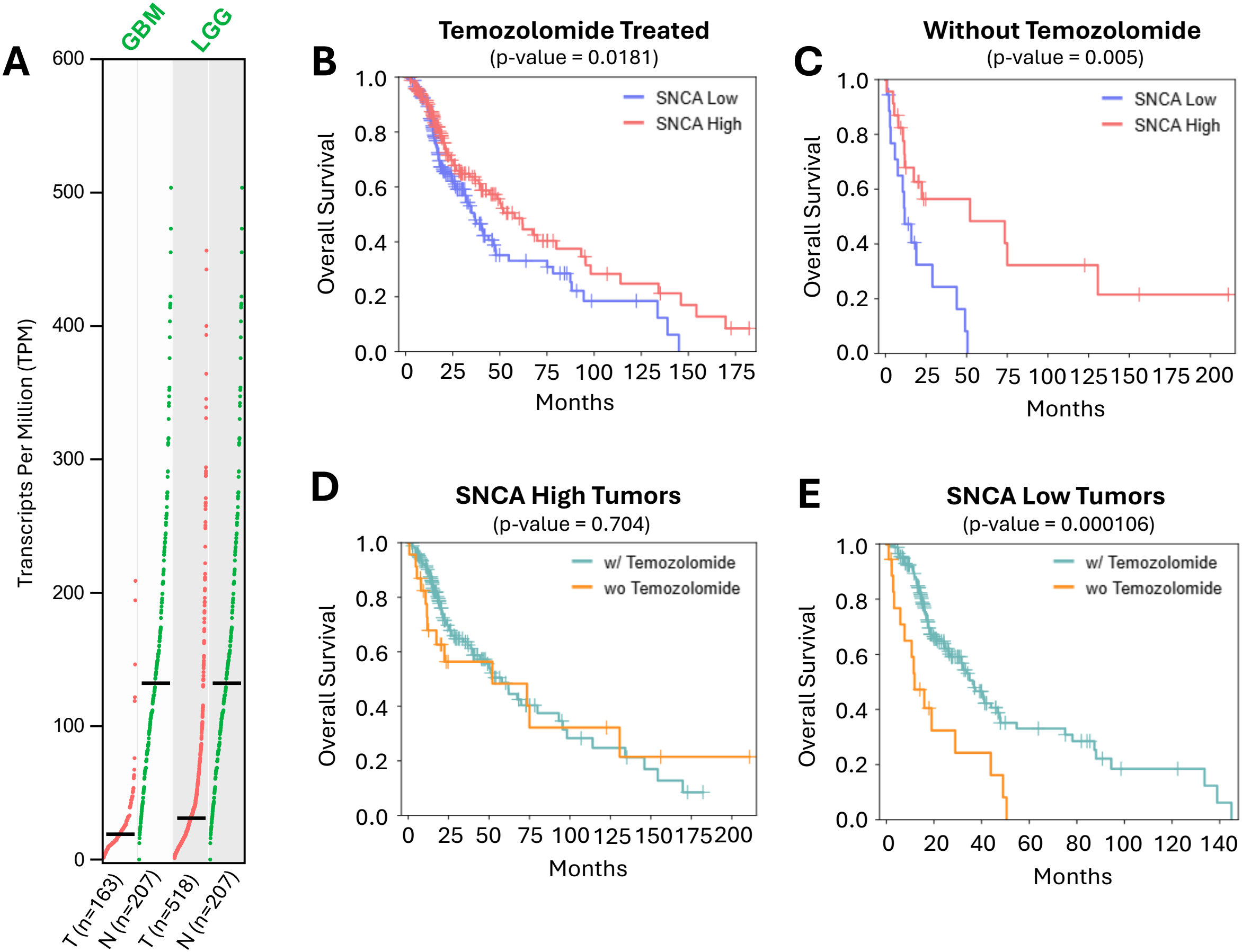
Reduced SNCA expression in brain tumors is associated with decreased overall survival. (**A**) SNCA expression is significantly reduced in glioblastoma (GBM) and lower-grade glioma (LGG) compared with non-neoplastic brain tissue. Kaplan–Meier survival analysis shows that low tumor SNCA expression is associated with shorter overall survival in patients treated with (**B**) or without (**C**) Temozolomide. Temozolomide treatment is not associated with a significant difference in overall survival in patients with high SNCA-expressing tumors (**D**), whereas it is associated with significantly longer overall survival in patients with low SNCA-expressing tumors (**E**).

### Single-cell transcriptomic analysis reveals low detectable SNCA expression across human GBM cell populations

To further characterize SNCA expression within the cellular heterogeneity of human glioblastoma, single-cell RNA sequencing data from the publicly available GSE131928 dataset were analyzed. UMAP dimensionality reduction identified distinct cellular populations within the dataset, which were annotated based on the presence or absence of cell type markers (**Fig. 2A**). Among the 16 identified cell populations, five were annotated as GBM-associated populations, including mesenchymal-like, progenitor-like, neuronal-like, and proliferating GBM populations (**Fig. 2A**). Visualization of SNCA expression across the entire cellular population demonstrated relatively higher SNCA expression in immune populations and oligodendrocytes (**Fig. 2B**, **Supplemental Fig. 1A-B**), but very low expression within the identified GBM clusters (**Fig. 2C**).

**Figure 2.**
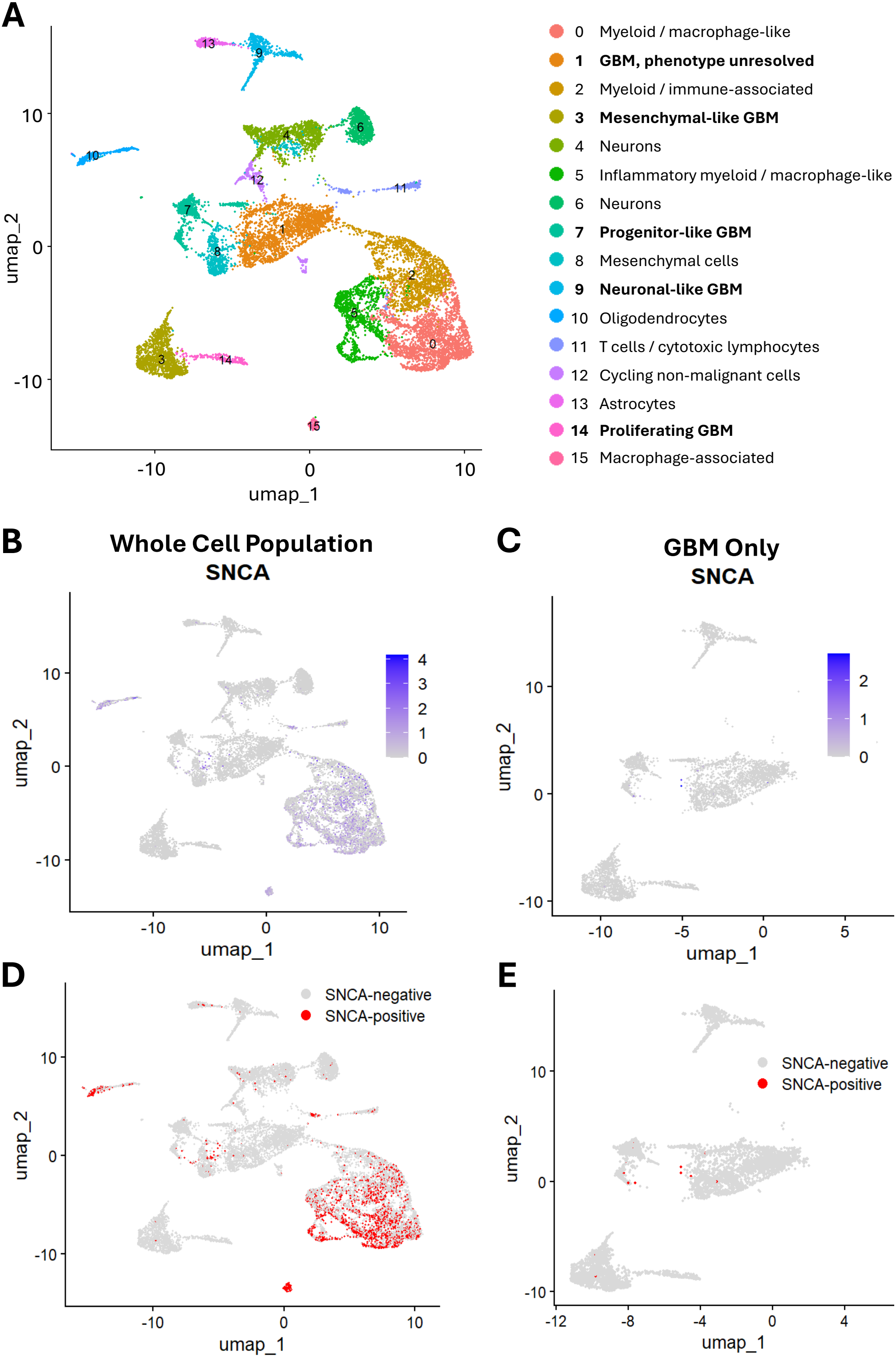
Single-cell transcriptomic analysis reveals markedly reduced SNCA expression in human GBM cell populations. Uniform Manifold Approximation and Projection (UMAP) visualization of single-cell RNA sequencing data from the GSE131928 dataset. (**A**) UMAP of the entire cell population, with individual clusters annotated according to cell type. (**B**) Feature plot depicting the distribution and relative expression levels of SNCA across the entire cell population. (**C**) Feature plot illustrating SNCA expression within the GBM cell population comprising clusters 1, 3, 7, 9, and 14. UMAP plots showing SNCA-positive cells (red) and SNCA-negative cells (gray) across the entire cell population (**D**) and within the GBM cell population (**E**). SNCA-positive cells were defined as cells with expression values greater than zero.

To further quantify the distribution of SNCA-expressing cells, cells were classified as SNCA-positive or SNCA-negative based on normalized expression values greater than zero or equal to zero, respectively. Across the entire cellular population, 1,967 of 13,987 cells (14.06%) were SNCA-positive, with the highest proportion of positive cells observed in macrophage-associated cluster 15 (93.5%), followed by myeloid/macrophage-like cluster 0 (37.56%), oligodendrocyte cluster 10 (35%), and inflammatory myeloid/macrophage-like cluster 5 (30.07%) (**Fig. 2D**, **Supplemental Fig. 1B**). In contrast, restricting the analysis to GBM-associated clusters revealed only 28 of 4,837 cells (0.58%) with detectable SNCA expression (**Fig. 2E**). Evaluation of individual GBM-associated clusters demonstrated that SNCA-positive cells accounted for 0.59% of cluster 1 (12/2,033 cells), 0.24% of cluster 3 (3/1,229 cells), 1.27% of cluster 7 (9/707 cells), and 0.64% of cluster 9 (4/628 cells), and no SNCA-positive cells were detected in cluster 14 (0/240 cells). Collectively, these findings demonstrate a marked difference in the distribution of detectable SNCA expression between non-malignant cellular populations and GBM-associated populations, with fewer than 1% of cells within the identified GBM clusters exhibiting detectable SNCA transcripts.

To examine whether reduced SNCA expression was also evident in bulk tumor tissue, SNCA expression was examined across four publicly available glioblastoma microarray datasets (GSE4290, GSE7696, GSE10878, and GSE16011) [15–18]. Consistent with the single-cell findings, SNCA expression was significantly downregulated in GBM compared with normal brain tissue across all four datasets (**Supplemental Fig. 2A**). To further investigate the potential functional implications of altered SNCA expression, Ingenuity Pathway Analysis (IPA) upstream regulator analysis was performed. SNCA was identified as a predicted regulator in the GSE16011 dataset, with multiple downstream molecular targets, including genes involved in cell-cycle progression (MKI67), apoptotic regulation (BAX, BCL2, MDM2, and TP53), and cellular growth signaling (MTOR and CTNNB1) (**Supplemental Fig. 2B**). Additionally, IPA network analysis of the GSE10878 dataset identified predicted activation of G1 phase entry and tumor cell cytokinesis in association with SNCA (Supplemental **Fig. 2C–D**). IPA further identified SNCA as an upstream regulator across the four datasets, suggesting that GBM tumors exhibit gene expression patterns consistent with altered SNCA-associated regulation (**Supplemental Fig. 2E**). Collectively, these findings support the consistent downregulation of SNCA in GBM and identify potential associations between SNCA-regulated molecular networks and cell cycle progression.

### SNCA expression is reduced within U87 glioblastoma xenografts in vivo

U87 GBM cells were stereotactically injected into the cerebral cortex of immunodeficient nude rats (n = 3). Following tumor development, brain tissues were collected and subjected to imaging mass cytometry (IMC) staining to evaluate the spatial distribution of SNCA within the tumor and surrounding brain tissue. Representative IMC images demonstrated the overall tissue architecture and corresponding magnified regions of interest, allowing for visualization of individual marker distributions within the tumor microenvironment (**Fig. 3**, **Supplemental Fig. 3**). Vimentin staining delineated the tumor region, consistent with the reported mesenchymal phenotype of U87 cells [19]. SNCA expression was markedly reduced within the vimentin-positive tumor region compared with the surrounding non-tumor brain tissue (**Fig. 3**). Histone 3 staining was more prominent within the tumor region than in the surrounding brain tissue. These findings provide in vivo evidence of reduced SNCA expression within U87 GBM xenografts and further support the decreased SNCA expression observed in human GBM transcriptomic datasets and single-cell RNA sequencing analyses.

**Figure 3.**
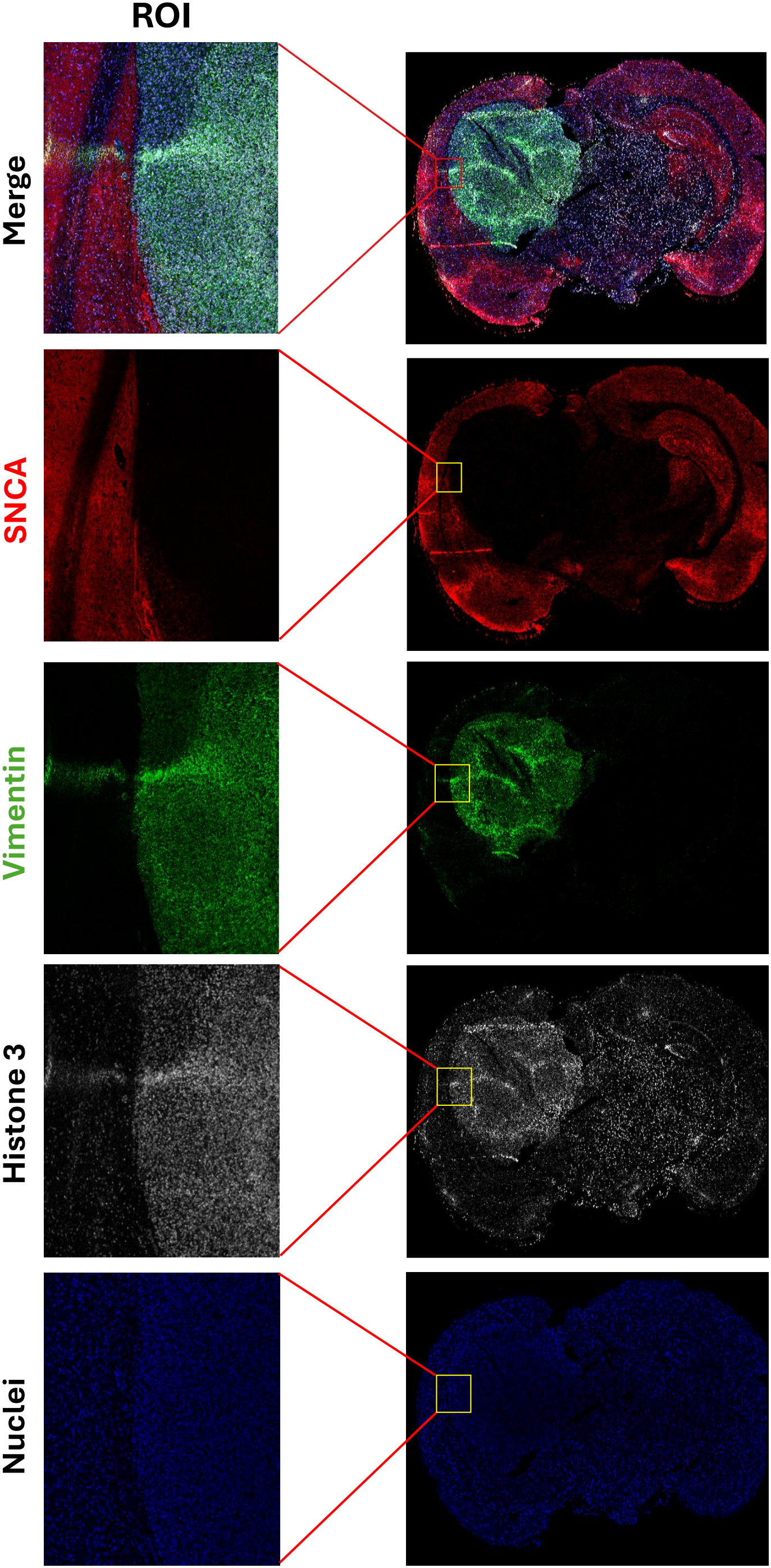
SNCA expression is reduced within U87-implanted tumors *in vivo*. Imaging mass cytometry (IMC) of brain tissue from nude rats implanted with U87 GBM cells. Representative preview-mode image (right) show the overall tissue architecture, with magnified images of the selected region of interest (ROI) acquired in cell mode (left). SNCA is shown in red, vimentin in green, histone in white, and nuclei in blue. SNCA expression is markedly reduced within the vimentin-positive tumor region compared with surrounding brain tissue.

### SNCA knockdown alters spheroid morphometric profiles in GBM cells

To examine the effects of SNCA knockdown on spheroid formation and morphology, U87, U251, and A1207 GBM cells and IMA 2.1 astrocytes were cultured under ultra-low attachment conditions for 24 h. Ten morphometric features were quantified using a custom ImageJ macro (**Supplemental Fig. 4**). SNCA knockdown induced distinct changes in spheroid morphology across the three GBM cell lines. In U87 cells, SNCA knockdown significantly increased spheroid area, perimeter, and convex area, without significant changes in shape-related features (**Fig. 4A-B**). In A1207 cells, SNCA knockdown significantly increased spheroid area, perimeter, and convex area while reducing circularity and solidity, indicating the formation of larger spheroids with more irregular boundaries (**Supplemental Fig. 5A-B**). In U251 cells, SNCA knockdown significantly increased aspect ratio and eccentricity without significant changes in spheroid area, suggesting a shift toward a more elongated morphology (**Supplemental Fig. 6A-B**). In contrast, IMA 2.1 astrocytes exhibited comparatively modest increase in area following SNCA knockdown, and no significant morphological changes (**Supplemental Fig. 7A-B**).

**Figure 4.**
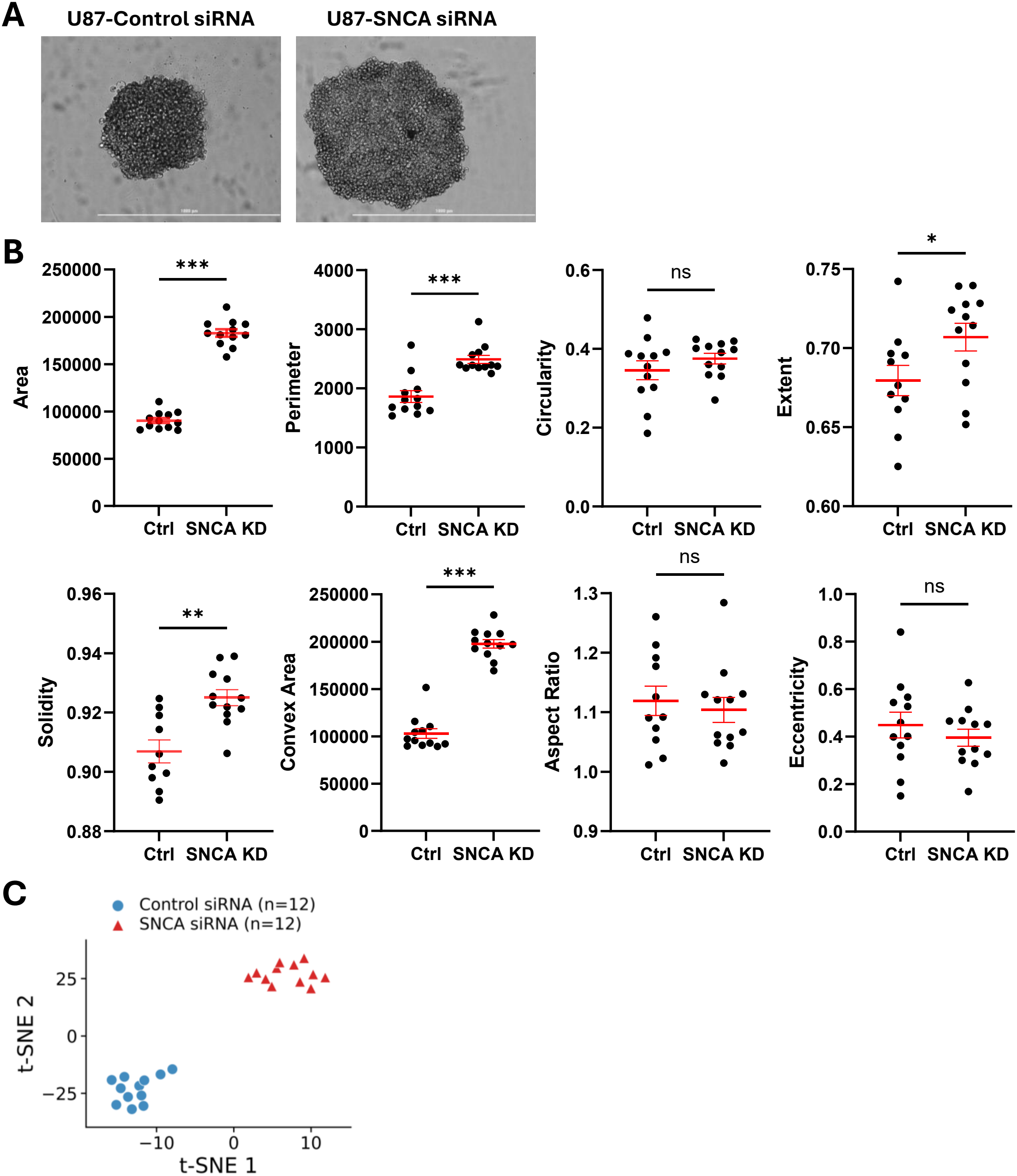
SNCA knockdown increases spheroid size and alters morphometric profiles in U87 GBM cells. (**A**) Representative bright-field images of spheroids formed by U87 cells treated with control or SNCA-targeting siRNA 24 h after seeding. (**B**) Quantification of spheroid morphometric features, including area, perimeter, circularity, extent, solidity, convex area, aspect ratio, and eccentricity, using a custom ImageJ macro. (**C**) t-SNE analysis of U87 spheroids based on ten morphometric features, showing distinct separation between the control and SNCA knockdown groups. Each data point represents an individual spheroid. *n* = 12 per group. Data in (**B**) are presented as mean ± SEM. *p < 0.05, **p** < 0.01, **p** < 0.001*; ns, not significant.

To further examine differences in overall spheroid morphometric profiles, t-SNE analysis was performed independently for each cell line using all ten morphometric features. U87 spheroids exhibited distinct separation between the control and SNCA knockdown groups (**Fig. 4C**), whereas partial separation was observed in A1207 (**Supplemental Fig. 5C**) and U251 (**Supplemental Fig. 6C**) spheroids. In contrast, the morphometric profiles of control and SNCA-depleted IMA 2.1 spheroids were less distinct (**Supplemental Fig. 7C**). Together, these findings demonstrate that SNCA knockdown alters spheroid size and morphology in a cell line-dependent manner, with more pronounced changes in GBM cells than in astrocytes. Given the pronounced increase in spheroid size and distinct separation of morphometric profiles observed in U87 cells, this cell line was selected for subsequent in vitro studies to further investigate the role of SNCA in GBM cell proliferation.

### Increased substrate stiffness reduces SNCA expression, and SNCA knockdown enhances proliferation-associated protein expression

To investigate the relationship between substrate stiffness and SNCA expression in glioblastoma cells, U87 cells were cultured on soft (1 kPa) and stiff (24 kPa) hydrogels. Immunofluorescence staining demonstrated reduced SNCA expression in cells cultured on stiff substrates compared with soft substrates (**Fig. 5A**). SNCA staining was predominantly cytoplasmic on soft substrates, with some nuclear staining apparent on stiff substrates. Consistent with these observations, immunoblotting confirmed a significant reduction in SNCA protein expression under stiff substrate conditions relative to soft substrates (**Fig. 5B**). These findings demonstrate that increased substrate stiffness suppresses SNCA expression in U87 GBM cells.

**Figure 5.**
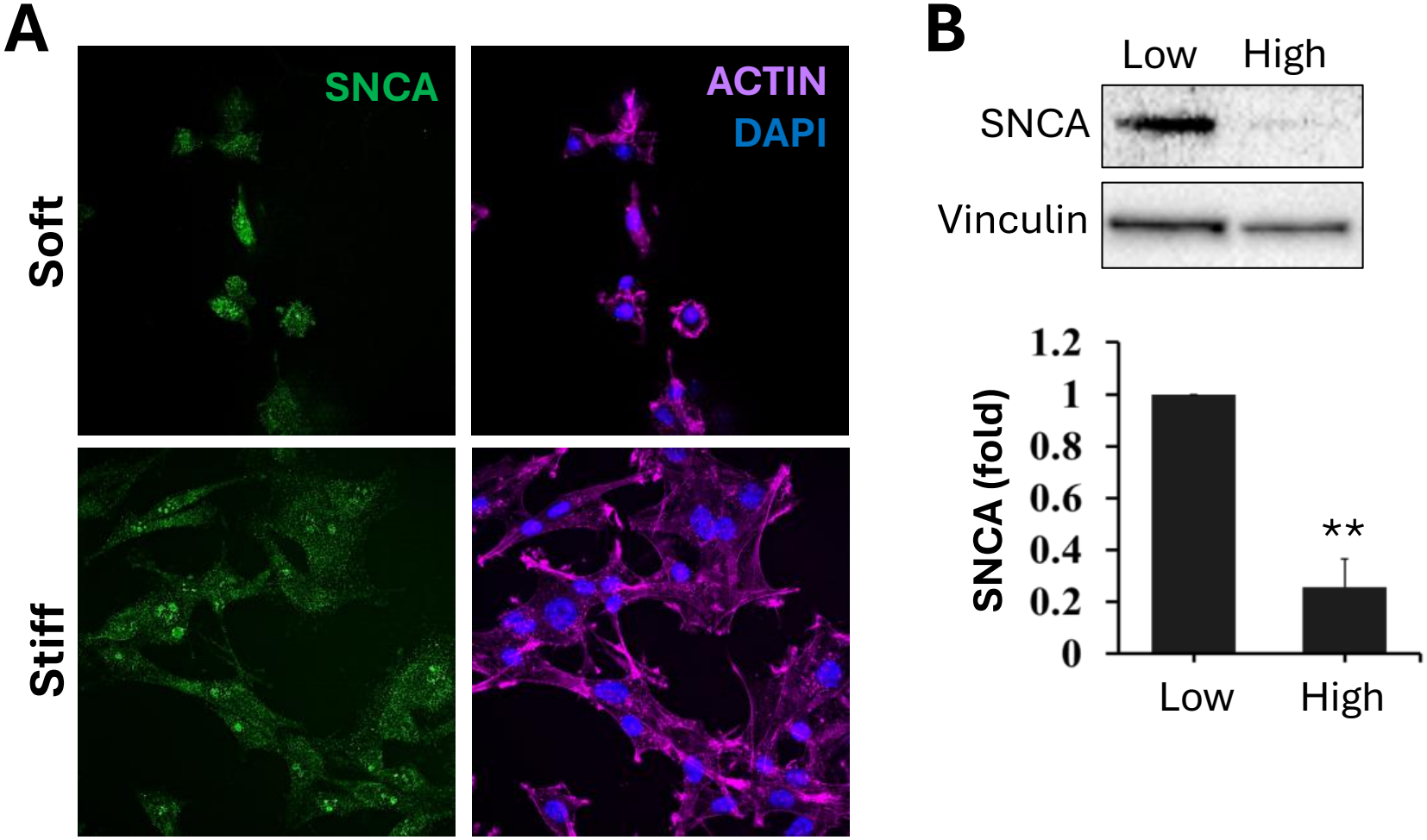
SNCA expression is suppressed in U87 cells cultured on stiff substrates. U87 cells were cultured on soft (1 kPa) and stiff (24 kPa) substrates and analyzed by immunofluorescence staining for SNCA (green), F-actin (magenta), and DAPI (blue). SNCA protein expression was further assessed by Western blotting of U87 cell lysates. Protein levels were normalized to vinculin and expressed as fold change relative to soft hydrogels (*n=4,* mean + SEM). *\*\*p < 0.01*.

To further investigate the functional consequences of reduced SNCA expression, U87 cells were transfected with control siRNA or SNCA-targeting siRNA (50 or 100 nM) and subsequently cultured on low-stiffness hydrogels for 24 h. Western blot analysis confirmed effective SNCA knockdown following siRNA treatment (**Fig. 6A**). Notably, SNCA depletion was accompanied by increased expression of multiple proteins associated with cell cycle progression and proliferation. Specifically, cyclin D and cyclin A expression were elevated following SNCA knockdown, suggesting SNCA regulates cyclin expression (**Fig. 6B–C**). Additionally, the levels of total histone H3 and phosphorylated histone H3 (pH3), a marker of mitotic activity, were increased following SNCA knockdown, suggesting enhanced mitotic activity (**Fig. 6D–E**). Expression of the cell cycle-associated transcription factor E2F1 was also elevated following SNCA depletion, which is one potential mechanism by which SNCA knockdown initiates cell cycling (**Fig. 6F**). Furthermore, SNCA knockdown increased the expression of anillin (ANLN), lamellipodin (LPD), and PDZ-binding kinase (PBK), which are associated with cytokinesis, cytoskeletal organization, and mitotic regulation, respectively (**Fig. 6G–I**).

**Figure 6.**
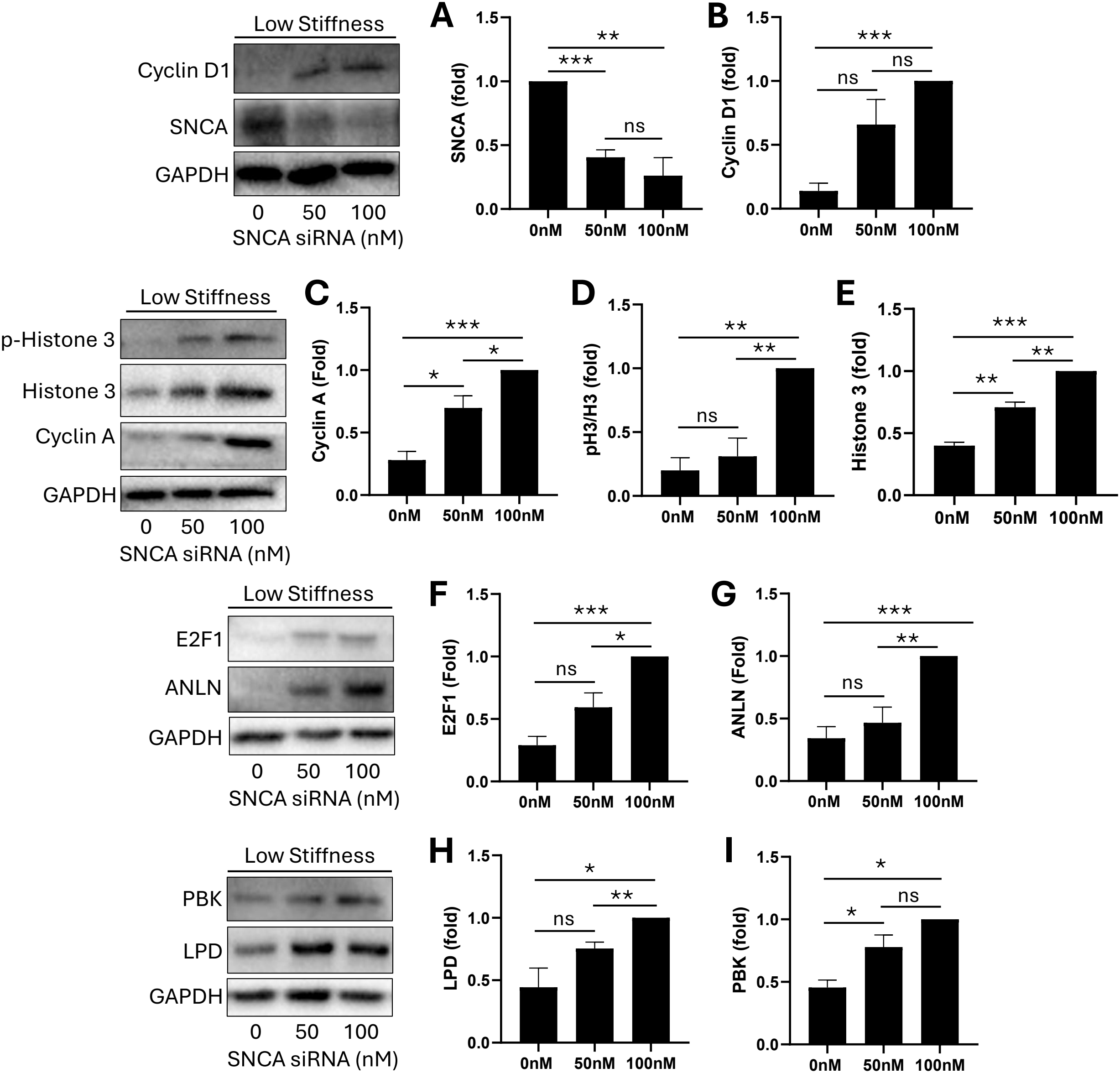
SNCA knockdown enhances proliferation-associated protein expression in glioblastoma cells cultured on low-stiffness substrates. **U87 cells** were transfected with control siRNA (50 nM) or SNCA-targeting siRNA (50 or 100 nM) and subsequently seeded onto low-stiffness hydrogels for 24 h prior to protein collection. Immunoblot analysis of SNCA (A) confirmed siRNA-mediated knockdown. Representative immunoblots and quantification of proliferation-associated proteins, including cyclin D1 (B), cyclin A2 (C), phosphorylated histone H3 (pH3) (D), total histone H3 (E), E2F1 (F), anillin (ANLN) (G), lamellipodin (LPD) (H), and PDZ-binding kinase (PBK) (I). Protein levels were normalized to GAPDH, except for pH3, which was normalized to total histone H3. Data are presented as fold change relative to the 100 nM SNCA siRNA condition. Data represent mean + SEM. *n = 3–4. *p < 0.05, **p < 0.01, ***p < 0.001; ns, not significant*.

Collectively, these findings demonstrate that SNCA expression is suppressed in U87 GBM cells cultured under increased substrate stiffness and that experimental depletion of SNCA under low-stiffness conditions is accompanied by increased expression of multiple proliferation-associated proteins. These observations suggest that SNCA may function as a negative regulator of proliferative signaling in GBM cells and identify SNCA loss as a potential contributor to stiffness-associated changes in glioblastoma cell behavior.

## Discussion

GBM is an aggressive primary brain malignancy characterized by extensive cellular heterogeneity, dysregulated proliferation, and remodeling of the tumor microenvironment. Although considerable attention has been directed toward identifying pathways that promote GBM progression, less is understood about the loss of proteins that may normally restrain tumor cell proliferation. In this study, we identify SNCA as a consistently downregulated gene in GBM and investigate its potential role in regulating tumor cell proliferation and mechanosensitive signaling. Using complementary transcriptomic, protein-level, and functional approaches, we demonstrate that SNCA expression is reduced in GBM, while SNCA depletion increases proliferation-associated protein levels under low-stiffness conditions and increases spheroid size in GBM, suggesting enhanced growth. Additionally, increased substrate stiffness suppresses SNCA expression in U87 cells, suggesting a potential relationship between extracellular matrix mechanics and SNCA regulation.

We integrated our bulk microarray findings with single-cell RNA sequencing analysis. Across four independent microarray datasets, SNCA expression was consistently reduced in GBM compared with normal brain tissue, suggesting that its downregulation is a reproducible feature of GBM. This observation is consistent with a recent study by Duplan et al. (2025), which reported reduced SNCA expression in human GBM biopsies and demonstrated that SNCA expression was substantially lower in malignant GBM cells compared with nonmalignant brain cell populations [12]. Their single-cell analysis further identified differences in SNCA expression among malignant cellular states, with relatively higher expression in oligodendrocyte progenitor-like cells. Similarly, our analysis demonstrated that detectable SNCA expression was largely restricted to a small fraction of cells within the identified GBM populations, however the progenitor-like GBM population did not show higher SNCA expression compared with the other subtypes. These findings provide additional evidence supporting the reduction of SNCA expression within malignant GBM cell populations and are consistent with the proposed tumor-suppressive function of α-synuclein. However, bulk microarray analyses cannot distinguish tumor cell-intrinsic changes in SNCA expression from differences in cellular composition, particularly given the high expression of SNCA in normal neuronal populations. Additionally, single-cell RNA sequencing is susceptible to transcript dropout, particularly for genes expressed at low abundance, meaning that cells without detectable SNCA transcripts cannot necessarily be considered devoid of SNCA expression. Nevertheless, consistent reduction in SNCA expression across four independent bulk expression datasets, our single-cell analysis, U87 xenografts, and previously published studies supports further investigation of its potential role in malignant cell behavior.

Given the consistent reduction of SNCA in GBM, we investigated whether its depletion influences tumor cell behavior. SNCA knockdown in U87 cells cultured on soft substrates increased the levels of several proteins associated with cell cycle progression, including cyclin D, cyclin A, E2F1, ANLN, and PBK. Additionally, increased histone H3 phosphorylation was consistent with enhanced mitotic activity. In complementary spheroid experiments, These molecular changes were accompanied by increased spheroid growth following SNCA depletion altered spheroid size and morphology. SNCA knockdown increased spheroid size in U87, U251, and A1207 GBM cells, whereas IMA 2.1 mouse astrocytes exhibited comparatively modest morphometric changes, suggesting a cellular context-dependent role for SNCA in growth regulation. The distinct morphometric responses among GBM cell lines may reflect the molecular and phenotypic heterogeneity characteristic of GBM [3, 20]. Although increased spheroid size may reflect enhanced cell proliferation, changes in cell aggregation, spheroid compaction, and cell-cell adhesion may also contribute.

The GBM microenvironment undergoes substantial extracellular matrix remodeling, which alters tissue mechanics and influences tumor cell behavior through mechanotransduction [5, 21, 22]. In our study, U87 cells cultured on stiff substrates exhibited reduced SNCA expression compared with cells cultured on soft substrates. Interestingly, SNCA depletion also increased proliferation-associated protein expression in U87 cells cultured on soft substrates, which have been shown to exhibit slowed proliferation in other 2D hydrogel systems [9, 23, 24]. These findings extend previous studies of the tumor-suppressive functions of SNCA [12, 13] by identifying its sensitivity to substrate stiffness. Notably, the induction of proliferation-associated proteins following SNCA depletion under low-stiffness conditions suggests that endogenous SNCA may restrain proliferative signaling even in a mechanically compliant environment. These findings raise the possibility that increased matrix stiffness promotes proliferative signaling not only by activating pro-proliferative pathways but also by suppressing endogenous negative regulators such as SNCA. However, the molecular pathways connecting matrix stiffness to SNCA regulation remain unknown. Whether SNCA mediates stiffness-dependent proliferative responses remains to be established.

The association of low tumor SNCA expression with shorter overall survival, together with the reduced SNCA expression observed across transcriptomic and xenograft analyses, supports further investigation of SNCA as a candidate prognostic biomarker in GBM. This is consistent with previous studies of SNCA in glioma [12, 13]. The exploratory temozolomide-stratified survival findings also warrant investigation of its potential relevance to treatment response, although they do not establish a treatment interaction.

In conclusion, this study identifies SNCA as a potentially important negative regulator of GBM cell proliferation. We demonstrate that SNCA expression is consistently reduced across multiple GBM datasets and experimental models, while its depletion enhances proliferation-associated protein levels under low-stiffness conditions and alters spheroid growth. Furthermore, increased substrate stiffness suppresses SNCA expression, identifying SNCA as a stiffness-responsive protein in U87 cells. Collectively, these findings identify a previously underexplored relationship between SNCA loss, proliferative signaling, and the mechanical tumor microenvironment and support further investigation of SNCA as a potential biomarker in GBM.

## Methods

### Kaplan-Meier Survival Analysis

SNCA expression and overall survival in glioma patients were evaluated using the Gene Expression Profiling Interactive Analysis 3 (GEPIA3) web server (https://gepia3.bioinfoliu.com/). SNCA expression was compared between glioblastoma (GBM), lower-grade glioma (LGG), and non-neoplastic brain tissue. Kaplan–Meier survival analyses were performed to evaluate the association between tumor SNCA expression and overall survival. Survival analyses were further stratified by SNCA expression (high versus low) and temozolomide treatment status. Statistical significance was determined using the log-rank test, with p<0.05 considered statistically significant.

### Differential Gene Expression

Publicly available microarray data from four independent GBM datasets (GSE4290, GSE7696, GSE10878, GSE16011) were analyzed using GEO2R to identify differentially expressed genes (DEGs) and examine *SNCA* expression [15–18]. For differential expression, statistical significance was defined as a Benjamini-Hochberg false discovery rate (FDR)-adjusted p-value < 0.05. DEGs were further filtered by an absolute log_2_ fold change ≥ 1.

### SNCA-Associated Pathway and Network Analysis

Ingenuity Pathway Analysis (IPA) was used to examine signaling pathways and predicted regulatory relationships associated with altered *SNCA* expression in GBM. The Upstream Regulators module of the Ingenuity Pathway Analysis (IPA) Core Analysis was used to visualize the predicted inhibition of SNCA and its associated downstream molecular interactions based on gene expression patterns. Pathways related to cell proliferation were evaluated, and SNCA-associated networks were examined to identify potential direct and indirect relationships with DEGs. IPA predictions were interpreted as hypotheses regarding pathway activity and regulatory interactions rather than experimentally established mechanisms.

### Single-Cell RNA Sequencing

Single-cell RNA sequencing data were obtained from the publicly available Gene Expression Omnibus (GEO) dataset GSE131928. Data processing and downstream analyses were performed in R using the Seurat package. Two gene expression matrices, each containing multiple samples, were imported and integrated into a single Seurat object for downstream analysis. Quality control filtering was performed to remove low-quality cells based on the number of detected genes, total UMI counts, and percentage of mitochondrial gene expression. Cells were retained according to the following criteria: nFeatureRNA>200, nFeatureRNA<6000, and mitochondrial gene expression below 10%. Following quality control, gene expression data were normalized using the LogNormalize method. Highly variable genes were identified, and the data were scaled prior to dimensionality reduction. Principal component analysis (PCA) was performed, followed by construction of a shared nearest neighbor (SNN) graph using the selected principal components. Unsupervised clustering was performed using a resolution parameter of 0.3, and UMAP was used to visualize cellular distributions and clustering patterns. SNCA expression was subsequently examined across individual cell clusters using Seurat’s visualization functions. Feature plots were generated to assess SNCA expression across the entire cellular population and within glioblastoma-associated clusters. SNCA-positive cells were defined as cells with normalized SNCA expression greater than zero. The percentage of SNCA-positive cells was calculated for each cluster, and violin plots and bar graphs were generated to visualize SNCA expression levels and the proportion of SNCA-expressing cells across clusters, respectively.

### U87 Xenograft Rat Model

Human U87 glioblastoma cells (100,000 cells suspended in 5 μL) were stereotactically injected into the cerebral cortex of T-cell-deficient nude rats (NIH-Foxn1rnu; *n* = 3), as previously described [25]. Animals were assessed daily for signs of pain and neurological impairment using the Grimace scale and Menzies scoring system. Animals displaying neurological deficits, an inability to feed or ambulate independently, or greater than 15% body weight loss underwent MRI evaluation prior to euthanasia on day 15 to verify tumor formation. Imaging was performed using a 9.4 T Bruker preclinical MRI system (Bruker, Billerica, MA, USA), with T1-weighted images acquired both before and following contrast administration. All animals were euthanized on day 17 under 5% isoflurane anesthesia, followed by decapitation and perfusion fixation with formalin. All animal procedures were conducted in accordance with protocols approved by the Institutional Animal Care and Use Committee (IACUC) at the University at Buffalo (PROTO202200068).

### Imaging Mass Cytometry

Imaging mass cytometry was performed using the Hyperion Imaging System (Standard BioTools) according to the manufacturer’s recommended protocol. Briefly, formalin-fixed paraffin-embedded tissue sections were prepared and stained with a metal-conjugated antibody panel targeting selected cellular markers: SNCA (Cat. No. 91H052158, Standard BioTools), histone 3 (Cat. No. 3176023D, Standard BioTools), and vimentin (Cat. No. 3143027D, Standard BioTools). Following antibody incubation and washing steps, the stained tissue sections were counterstained with an iridium-containing DNA intercalator to facilitate nuclear identification. Tissue regions of interest (ROIs) were selected for acquisition, and images were collected using the Hyperion Imaging System. Metal isotope signals were detected by time-of-flight mass spectrometry, generating spatially resolved images of individual antibody targets within the tissue. Preview mode was used to generate images of the entire panorama, while cell mode was used to resolve specific ROIs. Acquired images were processed and analyzed to evaluate marker expression and spatial distribution within the tissue.

### Cell Culture

Human GBM cell lines U87 (RRID:CVCL_0022), U251 (RRID:CVCL_0021), and A1207 (RRID:CVCL_8481) were cultured at 37°C in a humidified incubator with 5% CO_2_. Cells were maintained in high-glucose Dulbecco’s modified Eagle’s medium (DMEM; 4.5 g/L glucose with L-glutamine and without sodium pyruvate; 10-017-CV, Corning) supplemented with 10% fetal bovine serum (FBS; 35-010-CV, Corning), 1% HEPES buffer (25-060-CI, Corning), and 1% penicillin-streptomycin (30-002-CI, Corning). IMA 2.1 mouse astrocytes were cultured at 37°C in a humidified incubator with 5% CO_2_ and maintained in Minimum Essential Medium (MEM) supplemented with 10% FBS and 1% penicillin-streptomycin. For hydrogel experiments, cells were serum-starved for 48 h in DMEM containing 1 mg/mL heat-inactivated, fatty acid-free bovine serum albumin (BSA) to synchronize cells in the quiescent (G_0_) phase of the cell cycle. Serum-starved cells were seeded onto soft or stiff hydrogels in DMEM supplemented with 10% FBS. After 24 h, total cell lysates were collected for immunoblotting, or cells were fixed for immunostaining.

### Hydrogel Preparation

Soft (∼0.9 kPa) and stiff (∼24 kPa) fibronectin-infused polyacrylamide hydrogels were prepared as previously described [26, 27]. Glass coverslips were treated with 0.1M NaOH for 3 min and functionalized with 3-(trimethoxysilyl)propyl methacrylate (Cat. No. 440159, Sigma-Aldrich) to covalently anchor the hydrogels. A fibronectin solution (Cat. No. 341631-5MG, Sigma-Aldrich) was prepared by combining acrylic acid N-hydroxysuccinimide ester (1 mg/mL; Cat. No. A8060, Sigma-Aldrich) dissolved in DMSO with 1M Tris-HCl (pH 8.4) containing 0.075% fibronectin and incubating at 37°C for 1 h. The solution was mixed with water, acrylamide (Cat. No. 1610140, Bio-Rad), and bis-acrylamide (Cat. No. 1610142, Bio-Rad), and polymerization was initiated with ammonium persulfate (Cat. No. A3678, Sigma-Aldrich) and TEMED (Cat. No. J63734. AC, Thermo Fisher Scientific). This solution was dispensed onto functionalized coverslips and overlaid with coverslips treated with Sigmacote (Cat. No. SL2-100ML, Sigma-Aldrich). Following polymerization, the top coverslips were removed, and hydrogels were washed three times with DPBS for 15 min each and incubated in serum-free DMEM containing 1 mg/mL BSA for 1 h before cell seeding. Cells were seeded onto 24 × 24-mm hydrogels at 80–90% confluence for immunoblotting or 12-mm hydrogels at 50–60% confluence for immunostaining.

### siRNA Transfection

U87, U251, and A1207 human GBM cells or IMA 2.1 mouse astrocytes were transfected with 50 nM or 100 nM SNCA-targeting siRNA (Cat. No. AM16706, ID: 142086; Thermo Fisher Scientific) or a scrambled negative control siRNA (Silencer negative control siRNA; AM4636, Thermo Fisher Scientific) using Lipofectamine RNAiMAX (13778075, Thermo Fisher Scientific) in Opti-MEM (31985-070, Gibco) according to the manufacturer’s instructions. Following transfection, cells were either seeded onto hydrogels in culture medium supplemented with 10% FBS and cultured for 24 h before analysis or used to generate spheroids.

### Protein Extraction and Immunoblotting

After 24 h of culture on soft or stiff hydrogels, GBM cells or astrocytes were lysed by placing the hydrogels cell-side down on 150 µL of 5× sample buffer (250 mM Tris, pH 6.8, 10% SDS, 50% glycerol, 0.2% bromophenol blue, and 10 mM 2-mercaptoethanol) for 2 min. Lysates were heated to 100°C, and proteins were separated by 8-12% SDS-PAGE and electrophoretically transferred to polyvinylidene difluoride (PVDF) membranes. Membranes were blocked for 1 h in 1x Tris-buffered saline containing 0.1% Tween 20 (TBST) supplemented with 6% milk or 5% BSA, then incubated overnight at 4°C with primary antibodies against SNCA (Cat. No. 51510S, Cell Signaling), cyclin D1 (Cat. No. sc-20044, Santa Cruz), cyclin A2 (Cat. No. 81754S, Cell Signaling), phosphorylated-histone 3 (Cat. No. 9701S, Cell Signaling), histone 3 (Cat. No. 4499S, Cell Signaling), E2F1 (Cat. No. 3742S, Cell Signaling), anillin (ANLN; Cat. No. PA5-95590), PBK (Cat. No. 4942S, Cell Signaling), lamellipodin (LPD; NBP1-90859, Novus), and GAPDH (Cat. No. 10494-1-AP, Proteintech). Following TBST washes, membranes were incubated for 1 h at room temperature with HRP-conjugated goat anti-rabbit IgG (1:1000; SA00001-2, Proteintech) or goat anti-mouse IgG (Cat. No. SA00001-1, Proteintech). Bands were detected using Clarity Western (Cat. No. 170-5061, Bio-Rad) or Clarity Max Western ECL Substrate (Cat. No. 1705062, Bio-Rad) and imaged with a ChemiDoc MP system (Bio-Rad).

### Spheroid Formation, Imaging, and Morphometric Analysis

U87, U251, and A1207 human GBM cells or IMA 2.1 astrocytes treated with control or SNCA-targeting siRNA were seeded into ultra-low attachment round bottom 96-well microplates (cat. no. 7007, Corning) at 5,000 cells per well in culture medium supplemented with 10% FBS. Cells were incubated for 24 h at 37°C and 5% CO_2_ to allow spheroid formation, after which bright-field images of 12 spheroids per condition were acquired using the Cytation 1 imaging system, with imaging conditions maintained at 37°C and 5% CO_2_.

A custom ImageJ macro (see Supplementary Materials for ImageJ analysis script) was developed for automated batch processing and morphometric analysis of spheroid images (Supplemental Fig. 4). Images were converted to 8-bit grayscale and thresholded (0-105) to generate binary masks. The masks were further processed by filling internal holes before and after morphological opening (two iterations of erosion followed by two iterations of dilation) to remove thin connecting structures. Objects below the minimum area threshold (1,000 pixel^2^ for uncalibrated images) or intersecting image boundaries were excluded using the Analyze Particles function. Ten morphometric features were quantified for each segmented object: area, perimeter, circularity, solidity, extent, convex area, major axis length, minor axis length, aspect ratio, and eccentricity (see Supplemental Materials for detailed calculations). Measurements were exported to CSV files along with the corresponding source image filenames for subsequent analysis.

To visualize differences in overall spheroid morphometric profiles between control and SNCA knockdown groups, t-distributed stochastic neighbor embedding (t-SNE) analysis was performed independently for each cell line using all ten morphometric features. Features were standardized by Z-score normalization across both treatment groups within each cell line. Two-dimensional t-SNE embeddings were generated using the scikit-learn Python library with a perplexity of 5, principal component analysis (PCA) initialization, an automatic learning rate, and a random seed of 42. Each data point represented an individual spheroid.

### Immunofluorescence and Confocal Microscopy

U87 GBM cells cultured on soft and stiff hydrogels were fixed in 3.7% formaldehyde in DPBS for 1 h, washed three times with DPBS, and permeabilized with 0.4% Triton X-100 for 30 min. Cells were blocked for 1 h in blocking buffer (DPBS containing 5% BSA and 0.2% Triton X-100) and incubated with an SNCA primary antibody for 1 h. After washing with blocking buffer, cells were stained with a fluorescent secondary antibody and Alexa Fluor 594-phalloidin (Cat. No. A12381, Thermo Fisher Scientific) to visualize SNCA and F-actin, respectively. Samples were washed extensively with blocking buffer, rinsed with DPBS and sterile water, and mounted using DAPI-containing mounting medium for fluorescence microscopy. Images were acquired using a Leica TCS SP8 confocal microscope, with SNCA displayed in green, F-actin in magenta, and nuclei in blue.

### Statistical Analysis

Data are presented as mean + SEM. Sample sizes are indicated in the figure legends. For spheroid experiments, statistical outliers were identified and excluded using the ROUT (robust regression and outlier removal) method with a maximum false discovery rate (Q) of 1%. Statistical significance was assessed using paired, two-tailed Student’s t-test. Significance levels were defined as *\*p* < 0.05, *\*\*p < 0.01,* and *\*\*\*p < 0.001*.

## Acknowledgments

We thank Aidan Shapiro for assistance with bulk microarray data acquisition, and Rhonda Drewes for technical assistance with imaging mass cytometry staining and image acquisition.

## Author Contributions

Gabrielle Inserra and Gryson Bae conceived and designed the study, performed experiments, analyzed data, and wrote the manuscript. Khanh Pham performed experiments and analyzed data. Sarah Balghonaim performed experiments. Vincent Tutino conceived and designed the study, wrote and edited the manuscript, and acquired funding.

