## Supplemental Figures and Materials for "SNCA downregulation in glioblastoma: Stiffness-dependent regulation and association with proliferative signaling"

### Supplemental Figure 1

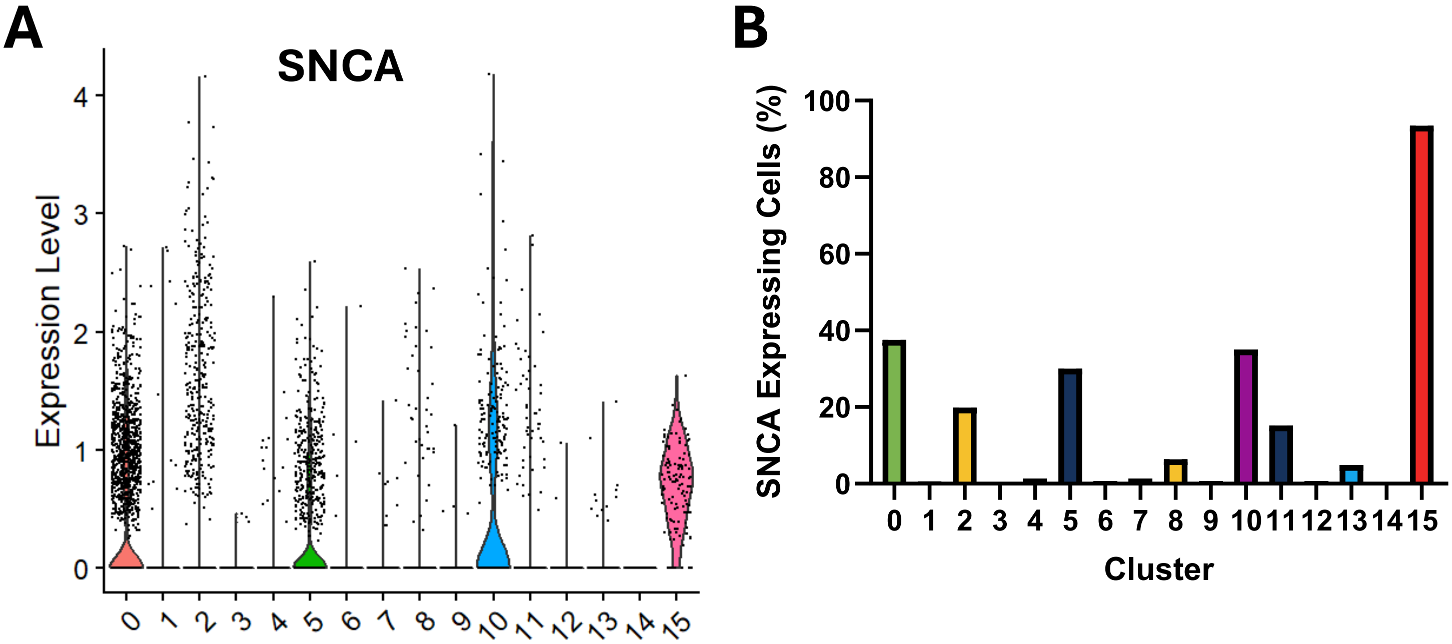



**Supplemental Figure 1. Distribution of SNCA expression and frequency of SNCA-positive cells across single-cell transcriptomic clusters.** Single-cell RNA sequencing data from the GSE131928 dataset were analyzed to characterize SNCA expression across the identified cell populations. (**A**) Violin plot depicting the distribution of SNCA expression across individual cell clusters. (**B**) Bar graph showing the percentage of SNCA-positive cells within each cluster. SNCA-positive cells defined as cells with expression values greater than zero.

### Supplemental Figure 2

**A**

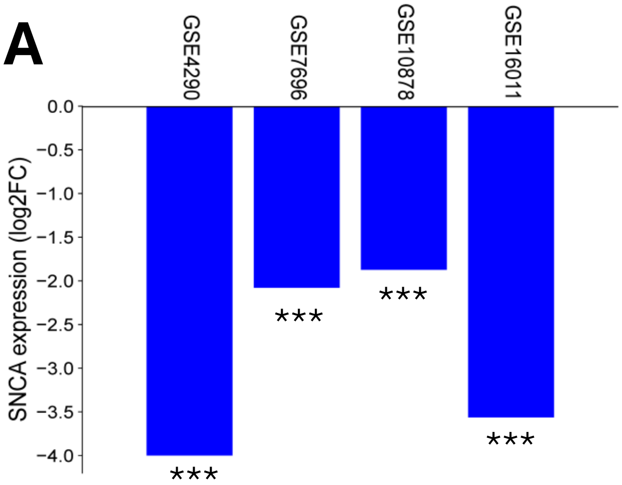


**B**

**GSE16011**

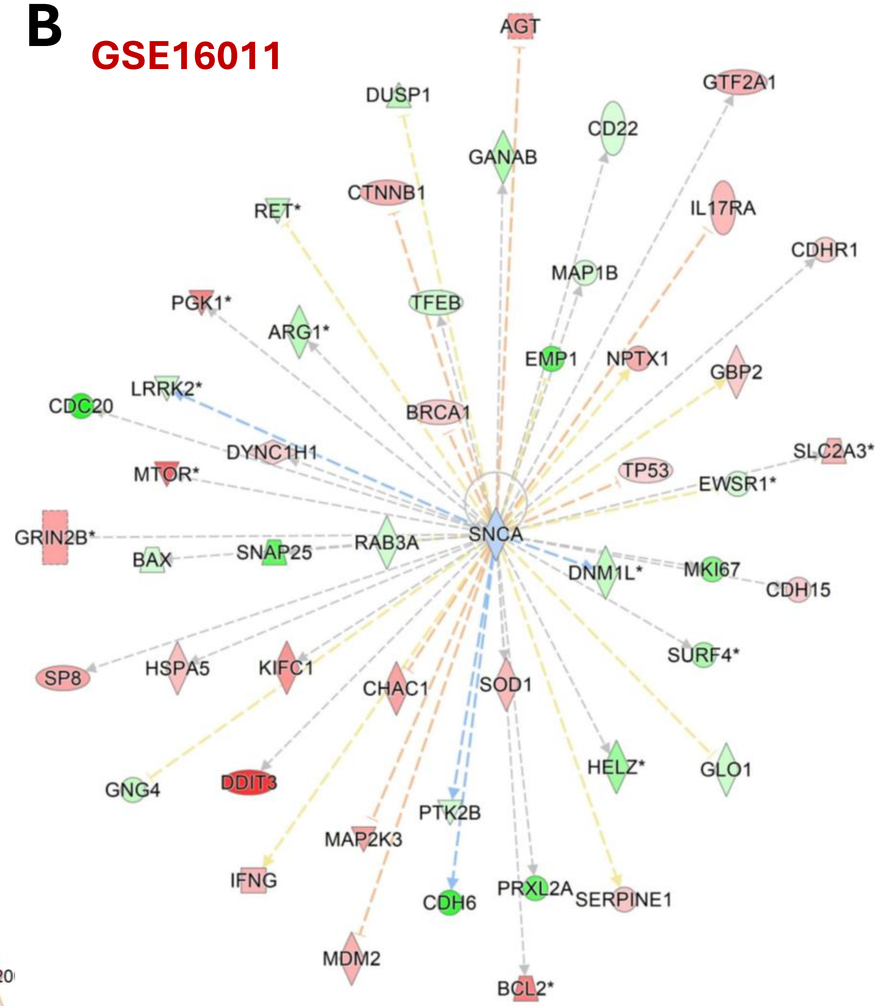


**C**

**GSE10878**

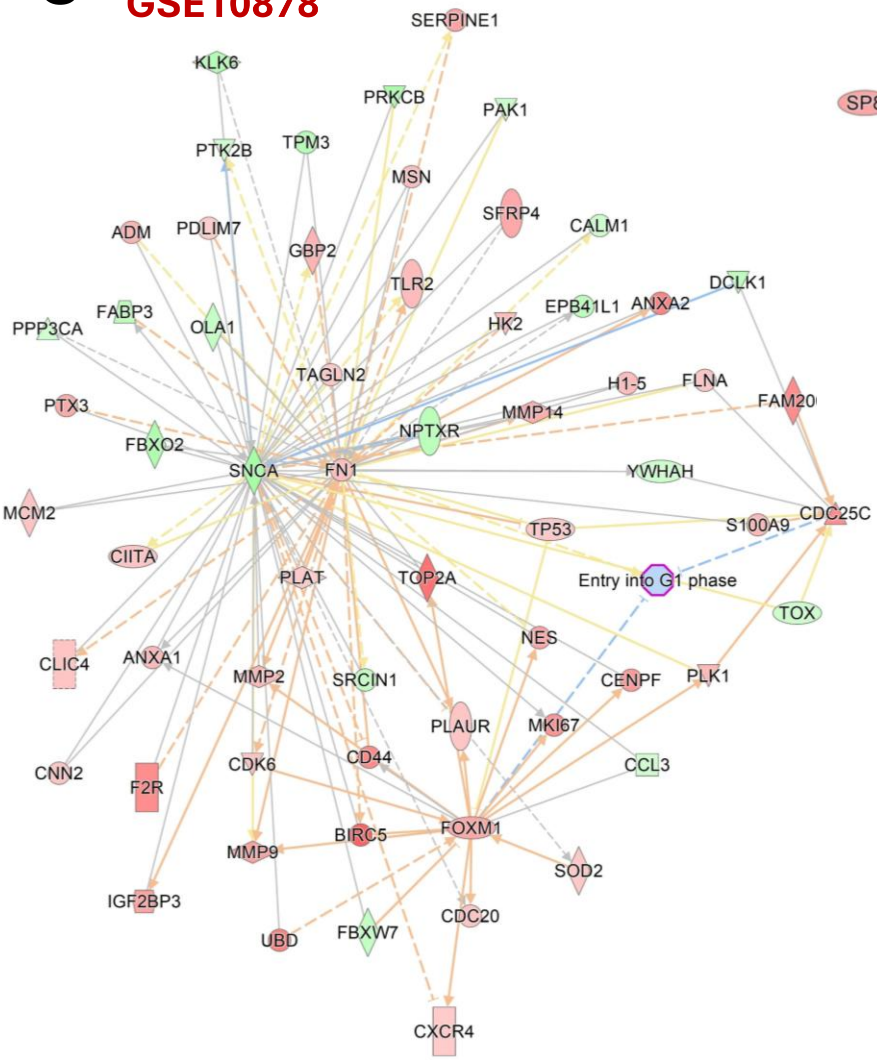


**D**

**GSE10878**

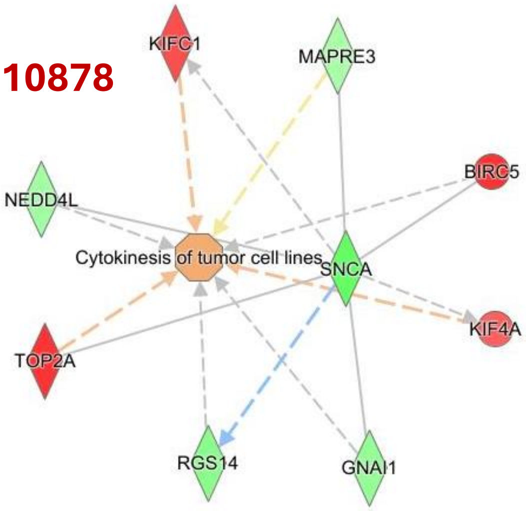


**E**

| | GSE4290 | GSE7696 | GSE10878 | GSE16011 |
| --- | --- | --- | --- | --- |
| Activation Score | -1.844 | -2.173 | -1.961 | -1.227 |
| p-value | 1.02E-46 | 5.36E-28 | 2.69E-31 | 1.35E-25 |

**Supplemental Figure 2. Transcriptomic analyses identify SNCA as a putative upstream regulator in GBM.** (**A**) Comparison of SNCA expression across four GBM microarray datasets (GSE4290, GSE7696, GSE10878, and GSE16011), showing consistent downregulation of SNCA in GBM relative to normal brain tissue. (**B**) IPA upstream regulator network showing predicted SNCA-associated regulatory relationships in the GSE16011 dataset. IPA networks showing the predicted activation of G1 phase entry (**C**) and tumor cell cytokinesis (**D**) associated with SNCA downregulation in the GSE10878 dataset. (**E**) Summary of SNCA identification as a putative upstream regulator across all four datasets, with corresponding activation z-scores and *P*-values.

### Supplemental Figure 3

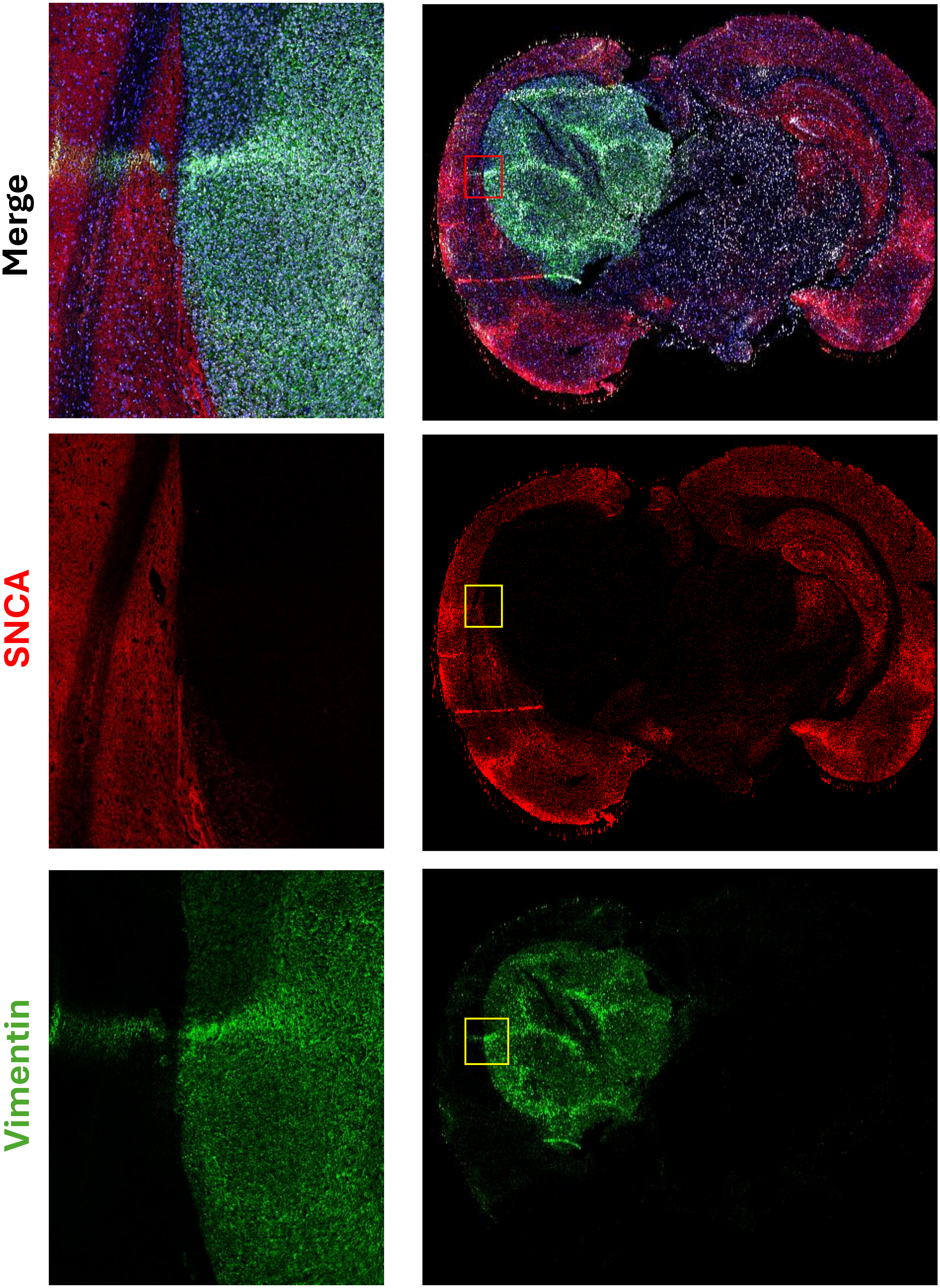



**Supplemental Figure 3. Enlarged regions of interest from imaging mass cytometry of U87-implanted tumors.** Higher-magnification images of selected regions of interest from Figure 3 showing SNCA (red), vimentin (green), histone (white), and nuclei (blue) within U87-implanted tumor tissue.

### Supplemental Figure 4

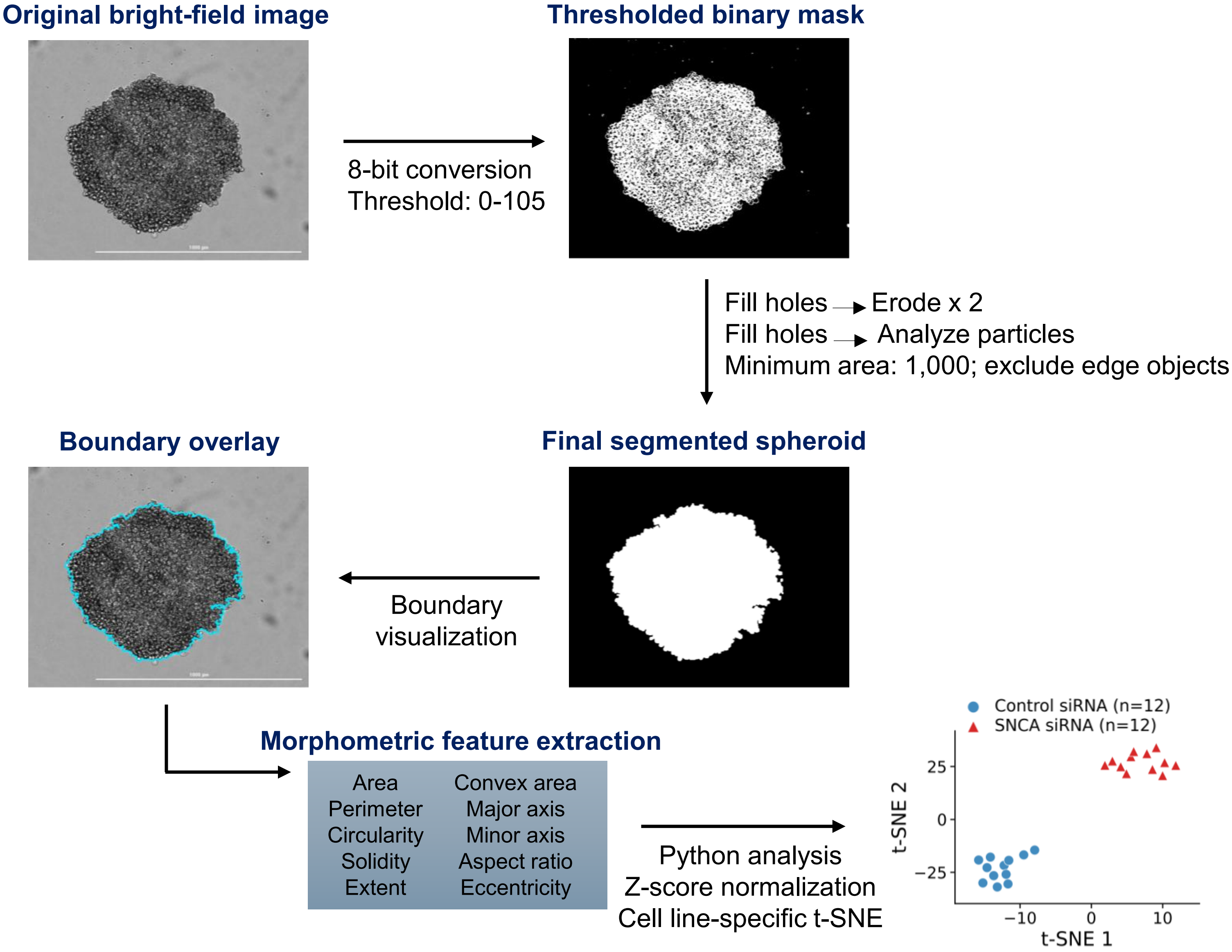



**Supplemental Figure 4. Workflow for automated spheroid image processing, morphometric feature extraction, and t-SNE analysis.** Representative bright-field images of spheroids acquired 24 h after seeding were processed using a custom ImageJ macro. Images were converted to 8-bit grayscale and thresholded (0–105) to generate binary masks. Final spheroid segmentation was achieved through hole filling, morphological opening (two iterations of erosion followed by two iterations of dilation), additional hole filling, and particle selection based on minimum area and edge exclusion criteria. The segmented spheroid boundary was overlaid on the original bright-field image to visualize segmentation accuracy. Ten morphometric features were quantified for each spheroid and exported as CSV files for subsequent analysis. Following Z-score normalization, t-SNE analysis was performed independently for each cell line using all ten morphometric features. A representative t-SNE plot of U87 spheroids treated with control or SNCA-targeting siRNA is shown. Each data point represents an individual spheroid.

### Supplemental Figure 5

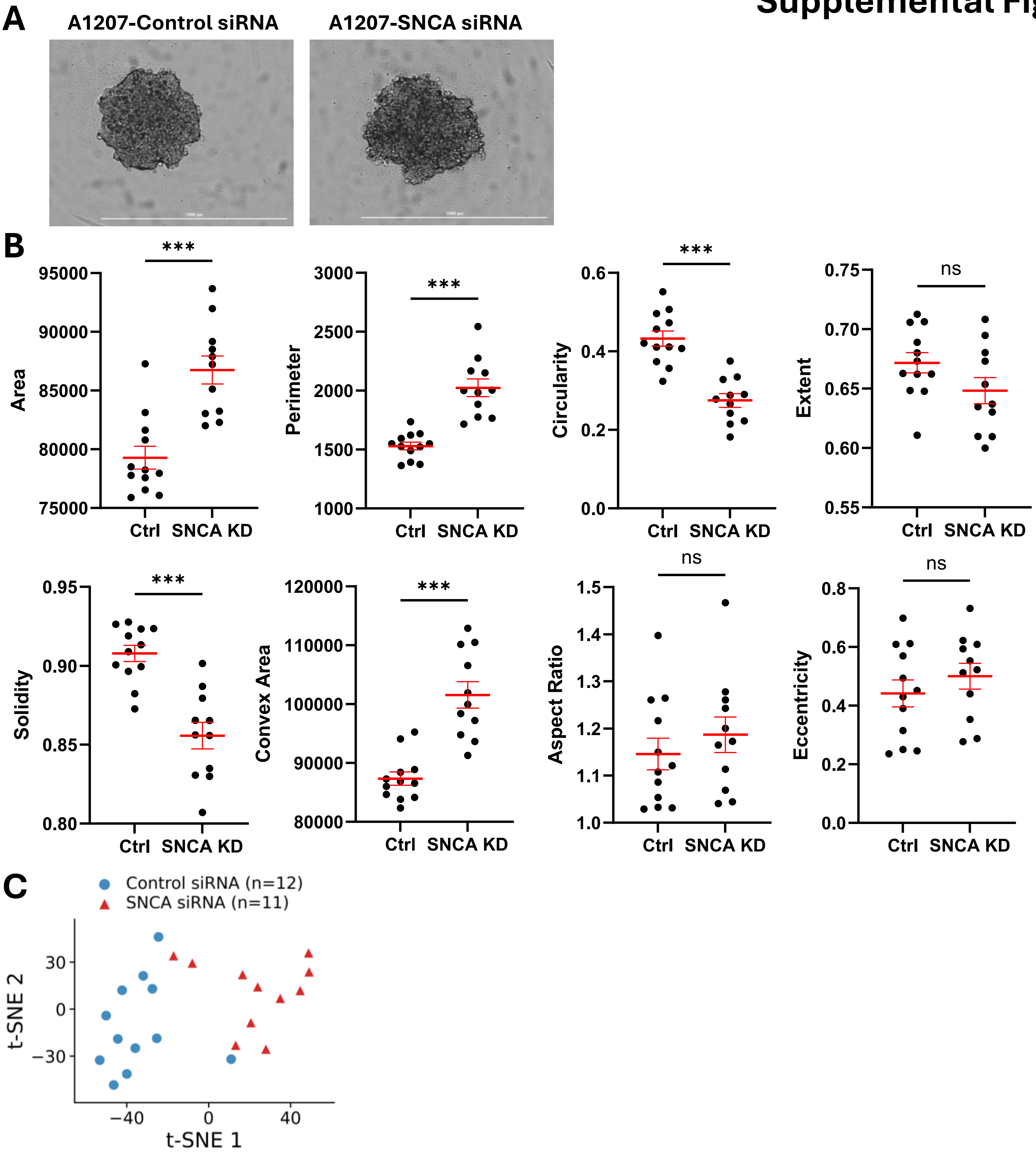


**Supplemental Figure 5. SNCA knockdown alters spheroid morphometric profiles in U251 GBM cells in A1207 GBM cells.** (**A**) Representative bright-field images of spheroids formed by A1207 cells treated with control or SNCA-targeting siRNA 24 h after seeding. (**B**) Quantification of spheroid morphometric features, including area, perimeter, circularity, extent, solidity, convex area, aspect ratio, and eccentricity, using a custom ImageJ macro. (**C**) t-SNE analysis of A1207 spheroids based on ten morphometric features, showing partial separation between the control and SNCA knockdown groups. Each data point represents an individual spheroid. $n = 12$ for control siRNA and 11 for SNCA siRNA. Data in (**B**) are presented as mean ± SEM. *$p < 0.05$, **$p < 0.01$, ***$p < 0.001$; ns, not significant.

### Supplemental Figure 6

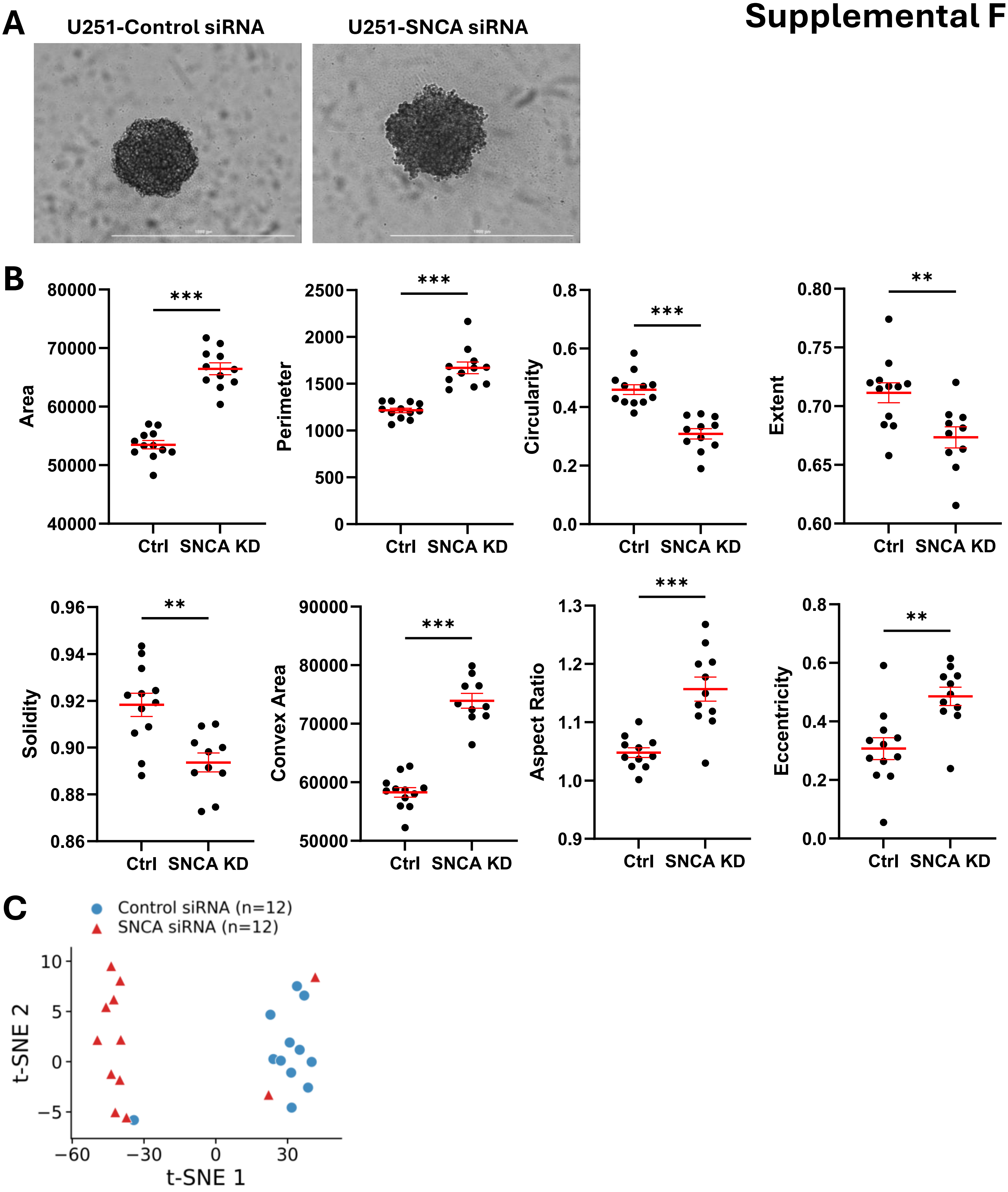



**Supplemental Figure 6. SNCA knockdown alters spheroid morphometric profiles in U251 GBM cells.** (**A**) Representative bright-field images of spheroids formed by U251 cells treated with control or SNCA-targeting siRNA 24 h after seeding. (**B**) Quantification of spheroid morphometric features, including area, perimeter, circularity, extent, solidity, convex area, aspect ratio, and eccentricity, using a custom ImageJ macro. (**C**) t-SNE analysis of U251 spheroids based on ten morphometric features, showing partial separation between the control and SNCA knockdown groups. Each data point represents an individual spheroid. $n = 12$ per group. Data in (**B**) are presented as mean ± SEM. $*p < 0.05$, $**p < 0.01$, $***p < 0.001$; ns, not significant.

### Supplemental Figure 7

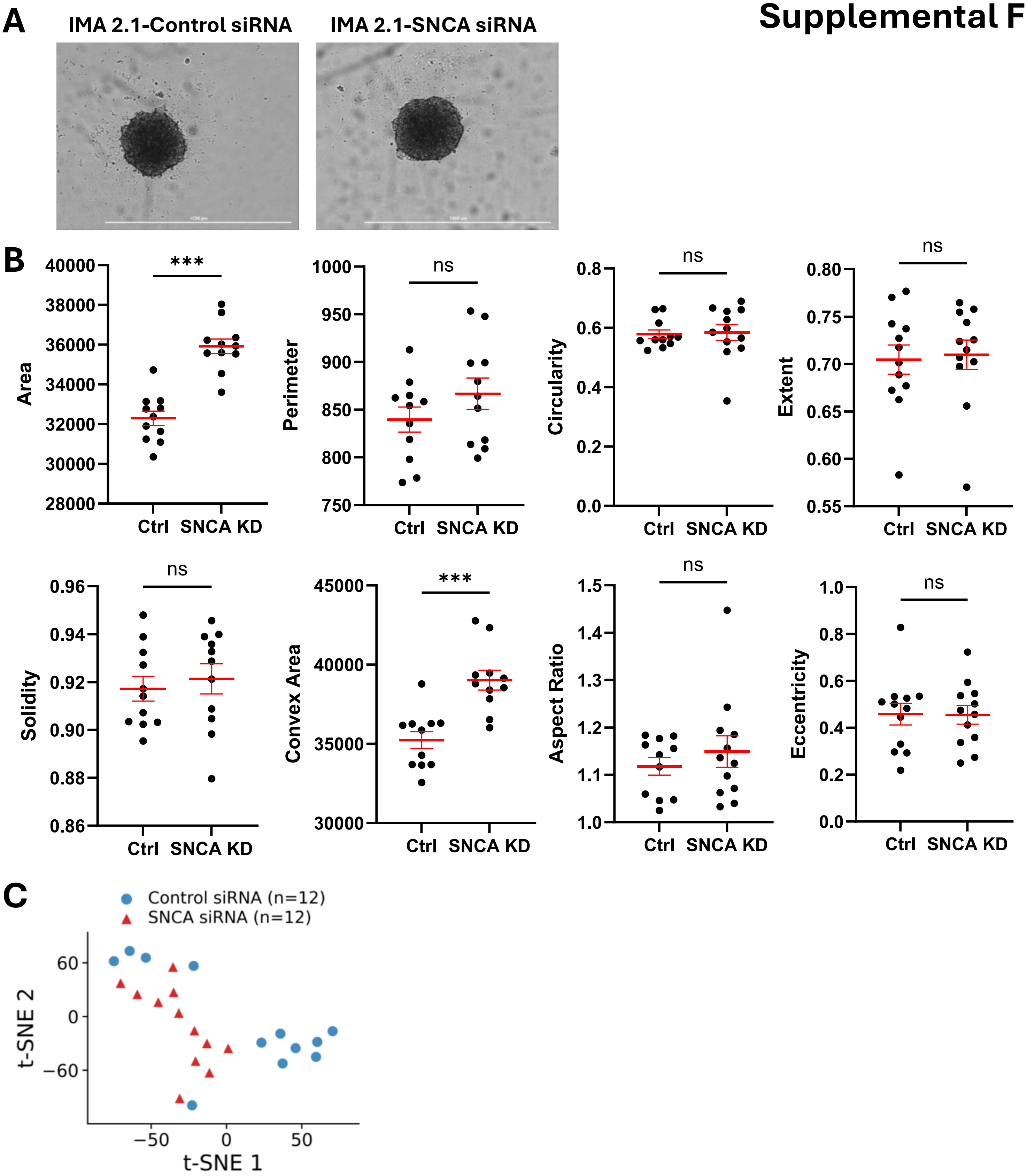



**Supplemental Figure 7. SNCA knockdown has limited effects on spheroid morphometric profiles in IMA 2.1 astrocytes.** (**A**) Representative bright-field images of spheroids formed by IMA 2.1 astrocytes treated with control or SNCA-targeting siRNA 24 h after seeding. (**B**) Quantification of spheroid morphometric features, including area, perimeter, circularity, extent, solidity, convex area, aspect ratio, and eccentricity, using a custom ImageJ macro. (**C**) t-SNE analysis of IMA 2.1 spheroids based on ten morphometric features, showing less distinct separation between the control and SNCA knockdown groups. Each data point represents an individual spheroid. $n = 12$ per group. Data in (**B**) are presented as mean ± SEM. $*p < 0.05$, $**p < 0.01$, $***p < 0.001$; ns, not significant.

### Supplemental Materials

#### Calculation of Spheroid Morphometric Features.

Six morphometric features (area, perimeter, circularity, solidity, major axis length, and minor axis length) were obtained directly from ImageJ measurements. Four additional morphometric features were calculated using the custom ImageJ macro as follows:

$$\boldsymbol{Extent} = \frac{A}{W \times H}$$

$$\boldsymbol{Convex\ area} = \frac{A}{S}$$

$$\boldsymbol{Aspect\ ratio} = \frac{L_{major}}{L_{minor}}$$

$$\boldsymbol{Eccentricity} = \sqrt{1 - (\frac{L_{minor}}{L_{major}})^2}$$

where A is the segmented spheroid area, W and H are the width and height of its bounding rectangle, S is solidity, and $L_{major}$ and $L_{minor}$ are the major and minor axis lengths of the fitted ellipse, respectively.

#### Custom ImageJ Macro.

```
// Batch analysis of all currently open 2D images. Output: Excel-compatible CSV.
requires("1.53"); if(nImages==0) exit("Open images first."); titles=getList("image.titles");
ids=newArray(titles.length); for(j=0;j<titles.length;j++){selectWindow(titles[j]);
ids[j]=getImageID();} Dialog.create("Batch spheroid analysis"); Dialog.addNumber("Lower
threshold (8-bit)",0); Dialog.addNumber("Upper threshold (8-bit)",105);
Dialog.addNumber("Minimum area (calibrated units squared)",1000); Dialog.addNumber("Core
opening radius (erosion iterations, pixels; 0 disables)",2); Dialog.addCheckbox("Exclude edge
particles",true); Dialog.addCheckbox("Keep masks open for inspection",true);
Dialog.addMessage("Existing Results will be cleared. Save them before continuing.");
Dialog.show(); lo=Dialog.getNumber(); hi=Dialog.getNumber(); minA=Dialog.getNumber();
opening=Dialog.getNumber(); edge=Dialog.getCheckbox(); keep=Dialog.getCheckbox();
if(lo<0||hi>255||lo>hi||minA<0||opening<0||opening>20||opening!=floor(opening)) exit("Invalid
settings"); dir=getDirectory("Choose CSV output folder"); if(dir=="") exit("Cancelled");
path=dir+"Spheroid_Batch_"+getTime()+".csv";
header="Filename,Particle,Status,LengthUnit,Area,Perimeter,Circularity,Solidity,Extent,Convex
Area,MajorAxis,MinorAxis,AspectRatio,Eccentricity,ThresholdLow,ThresholdHigh,MinimumA
rea,ExcludeEdges,OpeningIterations\n"; File.saveString(header,path); run("Set
Measurements...", "area perimeter bounding fit shape redirect=None decimal=6");
for(j=0;j<ids.length;j++){ selectImage(ids[j]); name=getTitle(); getDimensions(w,h,c,z,t);
getPixelSize(unit,pw,ph,pd); if(czt>1){writeStatus(path,name,"Skipped: not single 2D
image",unit,lo,hi,minA,edge,opening); continue;} run("Select None"); run("Duplicate...",
"title=BatchMask_"+j); mask=getImageID(); run("8-bit"); setThreshold(lo,hi);
```

```
setOption("BlackBackground",true); run("Convert to Mask"); run("Fill Holes");
if(opening>0){ run("Options...", "iterations=1 count=1 black"); for(k=0;k<opening;k++)
run("Erode"); for(k=0;k<opening;k++) run("Dilate"); run("Fill Holes"); } run("Clear Results");
opts="size="+minA+"-Infinity show=Nothing display"; if(edge) opts=opts+" exclude";
run("Analyze Particles...",opts); n=nResults; if(n==0) writeStatus(path,name,"No
particles",unit,lo,hi,minA,edge,opening); for(i=0;i<n;i++){ a=getResult("Area",i);
p=getResult("Perim.",i); circ=getResult("Circ.",i); sol=getResult("Solidity",i);
bw=getResult("Width",i); bh=getResult("Height",i); major=getResult("Major",i);
minor=getResult("Minor",i); extent=NaN; convex=NaN; ar=NaN; ecc=NaN; if(bwbh>0)
extent=a/(bwbh); if(sol>0) convex=a/sol; if(major>0 && minor>0){ar=major/minor;
ecc=sqrt(maxOf(0,1-pow(minor/major,2)));} quotedName=q(name); quotedUnit=q(unit);
line=quotedName+","+(i+1)+",OK,"+quotedUnit+","+a+","+p+","+circ+","+sol+","+extent+","+
convex+","+major+","+minor+","+ar+","+ecc+","+lo+","+hi+","+minA+","+edge+","+opening+
"\n"; File.append(line,path); } selectImage(mask); if(!keep) close(); } run("Clear Results");
showMessage("Batch complete","CSV saved to:\n"+path+"\nOpen it in Excel. Inspect masks
before using measurements."); function q(s){return """+replace(s,""","""")+""";} function
writeStatus(path,name,status,unit,lo,hi,minA,edge,opening){ qn=q(name); qs=q(status);
qu=q(unit);
row=qn+",,"+qs+","+qu+",,,,,,,,,,,"+lo+","+hi+","+minA+","+edge+","+opening+"\n";
File.append(row,path); }
```
